# Decoupling practice from essence: Open data sharing outstrips conceptual integration in a biological sciences department

**DOI:** 10.64898/2026.12.14.773955

**Authors:** Alli Spring, Haya Deeb, Andrew J. Millar

## Abstract

Survey-based studies of research data sharing have highlighted the challenges to implement Open Science in practice. This mixed-methods research examines an institutional context in Biology where manual scoring of a sample of research articles revealed very high rates of data sharing. We extend the earlier quantitative results to all research articles of 2019-2024 using programmatic analysis, which showed a continuing trend rising to 50% detected Open data sharing. We interviewed 30 lab heads to understand underlying personal, social and structural factors driving their practice, ultimately finding that Openness is very rarely articulated as a defining attribute of research data, in contrast to code, even in the context of frequent data sharing. Two-thirds of participants factor in both time and money when it comes to data they share. Eighty percent did not change their views on data sharing around the time of the COVID-19 pandemic, rather interviewees situated major shifts in openness around 2010–2017. Thematic analysis identified five categories of commentary, *Personal Values, Social Dynamics*, *Research Practice*, *The Temporal* and *Research Infrastructure*. We discuss the relative salience of journals, institutions and research funders, and the near-absence of learned societies when considering further opportunities to support researchers in Open Data practices.

## 2. Introduction

Per recent quantitative research, (Deeb et al., 2025) data sharing in the School of Biological Sciences (SBS) at the University of Edinburgh (UoE) appeared to be on the rise after 2020. This complementary, mixed-methods study was designed to investigate such perceptible increases in collaborative, interdisciplinary, and Open working. The quantitative portion of the investigation creates context for the qualitative portion, going beyond the earlier, manual evaluation of a sample of articles to programmatic analysis of the School’s total output. The Open Data Detection in Publications (ODDPub) software, a rule-based text-mining algorithm, detects open data and code sharing statements in scientific publications by searching for co-occurrences of availability keywords with repository names, accession numbers, or recognised file formats across the full article text (Riedel et al., 2020). Open data were detected in 43% of evaluated articles, with sharing rates rising from 39% in 2019 to 50% by 2024.

In the qualitative portion of this study, semi-structured interviews with research group leaders reveal nuanced insights into the data sharing practices of subfields within SBS. Though definitions of research data varied by lab and research group context, interviewees consistently spoke about the extent to which they share data as being highly contingent on journals’ specific policies and time available for them to do so. Furthermore, responding Principal Investigators (PI) cited changes in their views towards and practices around data sharing as occurring prior to the quantified increase from 2021.

This article continues in the following manner: we first describe the institutional and disciplinary context, then briefly review relevant STS and Open Science scholarship. We next present quantitative methods and results from a department–wide ODDPub analysis, followed by qualitative methods and thematic findings from semi–structured interviews. We conclude with a discussion of the implications for supporting Open, collaborative research within SBS and similar settings.

### Study Context

Among the seven schools comprising the College of Science and Engineering (CSE), the School of Biological Sciences (SBS) is the largest by number of researchers. Home to multiple traditions of biological research, it is recognised particularly for its work in molecular and cell biology in several contexts, and its unique strand of evolutionary and ecological research. The School is managed in six more narrowly focused institutes: Institute of Cell Biology; Institute of Quantitative Biology, Biochemistry and Biotechnology; Institute of Molecular Plant Sciences; Institute of Ecology and Evolution; Institute of Immunology and Infection Research, and the Institute of Stem Cell Research.

Research data are now important not only as the outputs that underpin research conclusions but also as the inputs for Artificial Intelligence (AI) analysis, where CSE has a strong tradition. At the time of writing, the authors’ Biological Research Data Management (BioRDM) team is the only domain-specific data management group in CSE. As an institution, the University actualised a Research Data Management policy in 2011, updated in 2021, and had earlier supported training and infrastructure in this area with professional services and academic staff, now based in Information Services.

As a field, the Biological Sciences appear to be sharing data at a relatively high rate as compared with others, in national metrics (“French Open Science Monitor,” 2025) and survey samples (Pennington et al., 2026). Currently, the PLOS Open Science Indicators dashboard is one resource capturing and publishing changes in the field’s practice over time, with their data indicating empirical increases in data sharing via repositories, the sharing of code, and pre-print posting since 2018 (Hrynaszkiewicz and Neylon, 2026; “PLOS Open Science Indicators dashboard,” n.d.). The ODDPub tool is one of several approaches used to evaluate data sharing in related, biomedical research fields, where data-sharing has usually been detected in under 20% of research articles (Hamilton et al., 2022; Riedel et al., 2020; Roche et al., 2022), contrasting with the higher rates in SBS samples (Deeb et al., 2025). In addition to journal policies (Hamilton et al., 2023), one factor that may partially explain this is the increased utilisation of automated experimental equipment for biological research that yields “born-digital” data, sequences and images. Specifically in SBS, relatively low commercial engagement coupled with relatively little human participant data could also contribute to a high rate of data sharing in this School. Therefore our study context is one where the challenges to data sharing might be substantially overcome.

### Literature Review

As this is a mixed-methods study, drawing predominately from the field of Science and Technology Studies (STS) for the literature review is intentional as it offers a depth of scholarship related to data and the social practices of science. Within STS, data is examined as an object of scientific inquiry though a precise, consensus-based definition has not been established. Borgman (2015, p.xviii) posits that data exist in context, arguing they are “neither truth nor reality,” but rather “representations of observations, objects, or other entities used as evidence of phenomena for the purposes of research or scholarship.” Seminal work by Star and Griesmer (1989, p.393) enables understanding of data as a “boundary object” capable of “inhabit[ing] several intersecting social worlds…*and* satisfy[ing] the informational requirements of each of them.” For the purposes of this study, shared heterogenous biological data is the “boundary object [that] ‘sits in the middle’ of a group of actors with divergent viewpoints,” (Star, 1989, p.46). We are purposely adopting a broad interpretation of Open data in an effort to most accurately capture the range of thinking, motivations, and practices when it comes to data sharing in SBS.

Bridging next into sharing practices, Wilkinson, et al. (2016) published their paradigm-shifting article on the FAIR Principles in 2016. The authors take the position that these principles around making data Findable, Accessible, Interoperable, and Reusable “provide a set of mileposts for data producers and publishers,” and “guide the implementation of the most basic levels of good Data Management and Stewardship practice…[ultimately] helping researchers adhere to the expectations and requirements of their funding agencies,” (Wilkinson et al., 2016, p.7). Upstream of these outcomes, however, are any range of influences on data curation, management, publication, and maintenance. To this point, Borgman (2015, p.13) writes: “Motivations to invest effort in making data useful to others vary by countless social, technical, political, economic, and contextual factors,” underscoring the intricacies of arriving to even one of the FAIR outcomes, let alone all four. The four FAIR outcomes need different infrastructure functions and practices, so it is neither obvious that they can be achieved broadly by what a practitioner might term “basic levels of good Data Management” in bioscience, nor that all four are always required in order for datasets to be successfully re-used; FAIR outcomes can therefore set a relatively high bar.

In the UK context, per UK Research and Innovation (UKRI), Open Research and Open Science are equivalent, leverage digital technologies, and pertain to the ways in which “research is performed and how knowledge is shared based on the principle that research should be as open as possible,” (“Ensuring open research,” n.d.). Internationally, UNESCO’s definition of Open Science is comprised of three key open elements: access to scientific knowledge, infrastructures, and engagement with society (including indigenous and traditional knowledge systems) (“Open science | UNESCO,” 2026); the University of Edinburgh has recently adopted UNESCO’s approach (University of Edinburgh, 2025). Open data stands apart from FAIR data in that it “can be freely used, modified, and shared by anyone for any purpose,” (“Defining Open in Open Data, Open Content and Open Knowledge,” n.d.).

Belying these overlapping definitions that capture concepts and practices, however, is an STS critique of Open Research and Open Science surrounding the issue of epistemic virtue (Attenborough, 2021). Both national and international institutions, researchers, and funders assign a moralised value to Open Research – primarily because it is Open – that impacts decisions around policy, practice, and financial support. These institutional and personal value sets are subsequently exercised via a range of reifying, performative actions including, but not limited to, signing declarations, engaging with pre-print culture, and publishing exclusively Open Access.

Closely linked to this idea and practice of Openness is research integrity. Across multiple definitions, research integrity is characterised by accountability and transparency; rigor, honesty, respect and openness also surface frequently (Lerouge et al., 2020; UK Research Integrity Office, n.d.). Literature on the topic is consistently paired with strands like culture building in universities (Moher et al., 2020; Robishaw et al., 2020), reproducibility (Resnik and Shamoo, 2017), and future trajectories to ensure its prioritization (Bouter, 2024; Zhaksylyk et al., 2023). Much like Openness, research integrity is both a value set and a performative practice that is consequential at individual, institutional and funder levels across the research landscape. Specifically, the practice of sharing data represents aspects of *researcher* integrity, opportunities to detect errors or fraud (Nahm, 2024), and “offers promise as a way to promote research integrity,” (Anderson, 2007, p.389).

Within the broader context of scholarship developed on data sharing practices in the Biological Sciences, the literature reflects consistent engagement with the topic, but via different methodological approaches. Past studies present recommended frameworks or taxonomies for the principles of data sharing (Gomes et al., 2022), with some offering concrete “how-to” approaches to manifest such principles. Other references reveal a focus on the ethics of data sharing (Duke and Porter, 2013), while additional articles spotlight particular hubs, pathways, and repositories for researchers to use (Chin and Lansing, 2004; Demir et al., 2010). Notable survey-based scholarship includes the work of Tenopir et al. (2011) and Tenopir et al. (2020); findings point to scientists’ broad willingness to share data, as well as constraints around time, funding, and storage options. In the qualitative research developed at least partially through interviews, funders (or other non-academic professionals) tend to emerge as the consulted cohort (Alharbi et al., 2021), though biological and life scientists are also the subject of some mixed-methods studies (Chung et al., 2016; Cooper, 2021; Enke et al., 2012).

Particularly relevant to this research, a review of a recent doctoral thesis (Dutoit, 2022) leveraging interviews and observations to develop a case study spotlights “the complexities” of defining, managing and determining the utility of data across disciplines and distributed teams (Tenopir, 2023). As will be shown throughout this article, Principal Investigators (PIs) in SBS are grappling with similar questions. These strands of STS scholarship, on data as boundary objects, metadata-as-process, FAIR/Open tensions, and epistemic virtue guided the design and content of the interview protocol and informed elements of our analysis and discussion. Given this spectrum of scholarship, and to the best of our knowledge at the time of writing, we submit that this study occupies a unique corner of the literature as a mixed-methods inquiry situated in a specific academic unit with high rates of data-sharing that leverages the experiences and views of principal investigators to evidence the findings from this overview of practice.

## 3. Materials and Methods

### Quantitative Data and Methods: Evaluating Data and Code Sharing in SBS

#### Publication Data Set

The SBS publication dataset was collected from the University of Edinburgh’s research information system, Pure, by filtering for research outputs affiliated to SBS published between 2019 and 2024. Co-author metadata from Pure was used to identify internal SBS authors. The dataset covers all research output types recorded in Pure; ODDPub was subsequently applied to the articles subset only. The full text files were retrieved via PDF links held in Pure. SBS published 2,937 articles across the six-year period, by 1,216 internal authors. 2,544 articles (87%) by 1,155 internal authors were successfully evaluated by ODDPub. The remaining 393 (13%) could not be assessed due to missing full text files and are recorded as “NA” throughout. The fraction of non-evaluated articles per year ranged from 10% (2021, 2022) to 21% (2023) with no trend over time. Supplemental Data File 1 includes the summary data for Open Data and Open code; please see the Data Availability Statement for full article-level data.

#### ODDPub and limitations

ODDPub (Open Data Detection in Publications) is a rule-based text-mining algorithm developed by the QUEST Center at the Berlin Institute of Health (Riedel et al., 2020). It detects open data and open code sharing by searching for co-occurrences of availability keywords with repository names, accession numbers or recognised file formats at sentence level within article full texts. It was designed and validated on biomedical literature. A publication is flagged as having open data (*is_open_data = TRUE*) when a structured sharing statement referencing a repository or accession number is detected. Statements such as “data available on request” are not flagged as open.

Additionally, ODDPub produces a structured set of output variables for each article, including:

- is_open_data → True or False
- open_data_category → Where the data has been shared
- is_reuse → True or False
- is_open_code → True or False
- is_code_reuse → True or False
- is_open_data_das/ is_open_code_cas → the text of the Data (or Code) Availability Statement from the article

ODDPub version 7.2.2 from November 2025 was applied to all SBS articles. Validation of an earlier version (v7.1.0) by the BioRDM team on SBS articles published 2014–2023 found a sensitivity of 44% and a specificity of 90% for open data detection (Deeb et al., 2025). The original ODDPub publication reported sensitivity of 73% and specificity of 97% on a PubMed-derived validation set (Riedel et al., 2020). These figures are not directly comparable, as they reflect different article corpora and tool versions. However, both indicate high specificity with few false positives and moderate sensitivity resulting in a meaningful proportion of open data sharing being missed. All detected rates reported here should therefore be read as partial but conservative lower bounds on actual sharing behaviour.

#### Author-Level Metrics

Author-level data-sharing frequencies were derived from ODDPub outputs for all SBS co-authors. For each author, three metrics were calculated: *ODDPub_papers* (the number of articles with a successful ODDPub evaluation; *Shared* (the number of articles in which open data was detected via *is_open_data = TRUE*); *Sharing Rate* (calculated as *Shared* ÷ *ODDPub_papers* and expressed as a percentage).

These metrics are calculated across all co-authored outputs and do not attribute leadership or primary responsibility for data sharing on any individual article. To reduce the influence of extreme values arising from small denominators, authors with one or two evaluated articles are excluded from the frequency distribution. The distribution (Figure 1b) is shared in Supplemental Data File 1, for full results please see the Data Availability Statement.

**Figure 1.**
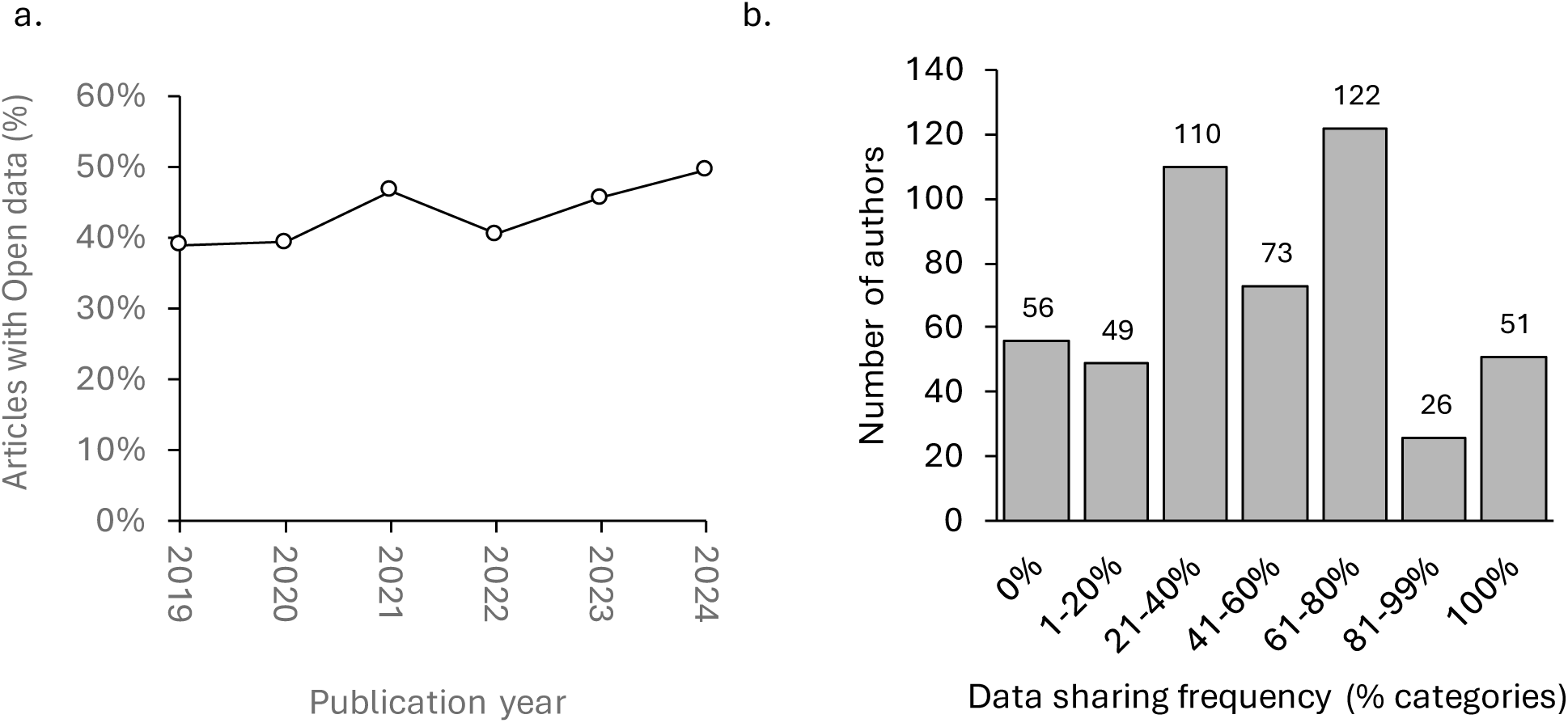
Detection of Open data in SBS articles by ODDPub. 1a. The fraction of evaluated SBS articles with detected Open data by year 2019 –2024. Number evaluated per year, 324-503. 1b. Mean frequency of data sharing per article for each SBS co-author with >= 3 evaluated articles in 2019-2024. Note categories are not equal, in order to separate 0% (no shared data) and 100% (data sharing in every article).

### Qualitative Data and Methods: Interviews and Analyses

#### Semi-Structured Interviews

Semi-structured interviews are a powerful complement for triangulating the quantitative research that was the original basis for this study as they add narrative context to positivist statistics, and may illuminate differences in motivation and perception at the individual and institutional level. In this study, semi-structured interviews conducted with PIs add texture and nuance to the longitudinal view of Open Research within this part of the University, grant insight into the localised realities of PIs and their labs, and offer diverse perspectives on the pragmatic nature of data sharing in this context.

Between August 2025 and February 2026, 30 semi-structured interviews were conducted with PIs (and additionally one accompanying PhD student brought in at the request of a PI so that they could give collaborative and more detailed replies, making for a total of 31 research participants) across all six SBS Institutes (Table 1). The intent was always to interview a representative sample across SBS; as participation in the study was entirely voluntary, the distributions of participants varied across institute, career stage, or other characteristics. Interviews were conducted to better understand the following areas of data sharing practice within SBS, following a three-part protocol (Supplemental File 1, and see Data Availability): the ways in which Open Research is defined across the institution and how PIs see their labs as doing it through their work; the range of factors that influence what data is (or is not) shared and why; the perceptible changes over time as seen by PIs between their views and practices when it comes to sharing data, as well as those of their colleagues. Interviews were designed to yield an overview of practice and motivations, as well as to spotlight the ways in which participants considered any intersections between their work and the wider Open Science movement. Selected quotations (as permitted by participants) are included in the study’s thematic analysis. A larger selection of more extensive quotations is shared in an earlier working paper (Spring and Millar, 2026).

**Table 1.** Anonymised list of interview participants. Quotations from participants are cited in the main text using the R numbers listed, R1-R31. Institute abbreviations: ICB, Institute of Cell Biology; IEE, Institute of Ecology and Evolution; IIIR, Institute of Immunology and Infection Research; IMPS, Institute of Molecular Plant Sciences; IQB3, Institute of Quantitative Biology, Biochemistry and Biotechnology; ISCR, Institute of Stem Cell Research.

| **R** | **Institute** | **Interview Date** | **R** | **Institute** | **Interview Date** |
|---|---|---|---|---|---|
| 1 | ICB | Nov. 26, 2025 | 17 | IEE | Sept. 15, 2025 |
| 2 | ICB | Feb. 25, 2026 | 18 | IIIR | Aug. 14, 2025 |
| 3 | ICB | Nov. 12, 2025 | 19 | IIIR | Aug. 29, 2025 |
| 4 | ICB | Dec. 11, 2025 | 20 | IIIR | Sept. 10, 2025 |
| 5 | ICB | Nov. 19, 2025 | 21 | IMPS | Oct. 1, 2025 |
| 6 | ICB | Nov. 24, 2025 | 22 | IMPS | Nov. 24, 2025 |
| 7 | ICB | Nov. 28, 2025 | 23 | IQB3 | Dec. 10, 2025 |
| 8 | ICB | Sept. 17, 2025 | 24 | IQB3 | Dec. 10, 2025 |
| 9 | IEE | Nov. 19, 2025 | 25 | IQB3 | Oct. 30, 2025 |
| 10 | IEE | Oct. 29, 2025 | 26 | IQB3 | Sept. 22, 2025 |
| 11 | IEE | Oct. 22, 2025 | 27 | IQB3 | Jan. 7, 2026 |
| 12 | IEE | Sept. 24, 2025 | 28 | IQB3 | Oct. 2, 2025 |
| 13 | IEE | Sept. 29, 2025 | 29 | IQB3 | Oct. 6, 2025 |
| 14 | IEE | Feb. 11, 2026 | 30 | ISCR | Aug. 18, 2025 |
| 15 | IEE | Dec. 10, 2025 | 31 | ISCR | Oct. 9, 2025 |
| 16 | IEE | Oct. 23, 2025 |  |  |  |

#### Thematic Analysis

Defined as a “method for identifying, analyzing, and interpreting patterns of meaning (‘themes’) within qualitative data,” thematic analysis is a versatile tool in qualitative research (Clarke and Braun, 2017). Given this mixed-methods study’s aims, leveraging a research method rather than a methodology enables interpretation of qualitative data outside the constraints of a particular theory. Thematic analysis can be applied to “identify patterns within and across data in relation to participants’ lived experience, views and perspectives, and behaviour and practices; ‘experiential’ research which seeks to understand what participants’ think, feel, and do,” (Clarke and Braun, 2017, p.297). Running parallel to the inductive coding process outlined next, thematic analysis entails the following stages: immersing oneself in the data, generating initial codes, searching for themes, reviewing themes, defining and naming themes, and finally producing the report (Riger and Sigurvinsdottir, 2015).

Inductive approaches are applied strategically to qualitative data for the purposes of data reduction, and ultimately conclusion verification, “through the development of summary themes or categories,” (Thomas, 2006, p.239). Thomas’ (2006, pp.241-242) five-step approach to inductive coding entails preparing the raw data in a common format, reading the raw data closely, creating categories, determining codes and categorisation by checking for alignment and overlap, and refining broader categories by defining sub-categories. Raw data in the form of exact interview transcripts was transcribed using the Microsoft Office365 AI-enabled transcription function, edited manually, and returned to interviewees. BioRDM team members were consulted during the coding process to react as trained biologists and archivists to the proposed categorisation. The consultation yielded important insights for reconfiguring and renaming select (sub-) categories. Ultimately, the inductive coding process, operationalised via NVivo15 software (Lumivero, Bordeaux), produced 5 categories and 26 sub-categories.

#### Limitations

Key limitations of the qualitative component of this study include: sampling, generalisability, and reproducibility. Sampling represents one limitation as participation was entirely voluntary, therefore findings only represent a convenience sample of PIs in SBS. All six Institutes in the School were represented by participant numbers that roughly reflected the number of PIs in each Institute, though participants were not uniformly advocates of Openness in their responses. As will be corroborated later through the quantitative findings, these qualitative research participants represented the full range of observed data-sharing rates, from 0% to 100% of their co-authored articles sharing data. Concerning research generalisability and reproducibility, they are issues worth discussing, though they are not objectively limitations. Qualitative findings are reflective of practices, experiences, and views within SBS; there is no claim, however, that these findings could be generalised to represent the whole the College of Science and Engineering nor the University. Regarding reproducibility, while the semi-structured interview protocol could undoubtedly be reproduced, the thematically analysed and inductively coded findings would not be replicated as they are contingent on interviewees’ responses in which past experiences, current circumstances, and personal factors are embedded inextricably.

#### Research Ethics & Positionality

This study was approved by the SBS Ethics Review Committee in 2018. For the qualitative portion, all participants were provided a Participant Information Sheet, were required to electronically sign an e-Consent Form, received an exact transcript of their interview with the opportunity to clarify any content, and could withdraw from the study before a specified date. No participants withdrew, only three requested very minor adjustments to their transcripts, and all but two consented to being quoted. Participants did not receive any material incentives in accordance with the School’s limited hospitality measures.

Regarding positionality, Spring is a trained social scientist but not a biologist. This impacted interviews in two discernable ways: first, multiple interviewees paused some of their own replies to check about the level of technicality they could or should speak with in the interview; second, multiple interviewees appeared to find more sociological questions related to the factors that influence their data sharing practice unanticipated as evidenced by the mentions of not having thought about it prior, seeming unsettled by the conceptual basis of the questions when they may have expected an empirical question instead, and exercising common delay tactics such as saying what they were just asked was a “good question.” In these instances, Spring consistently encouraged PIs to speak with the level of specificity and technical vernacular they felt most comfortable with to express themselves accurately, and either rephrased or narrowed the question. Relatedly Millar supervised the study after holding roles in SBS leadership. Multiple PIs shared their reason for agreeing to be interviewed hinged on him being credibly seen as a colleague who motivates others and galvanises support for causes he values.

## 4. Findings and Results

### Quantitative Results

Of the 2,937 articles published in SBS between 2019 and 2024, ODDPub successfully evaluated 2,544 or 87% of the corpus, a mean of 424 articles per study year. The prior Deeb et al. (2025) study focused on manual assessment that could only score 55 articles per study year, excluded the large Institute for Evolution and Ecology, and used ODDPub as an adjunct. This study utilised ODDPub to scale the analysis to the full corpus, ultimately showing that the trend suggested in the previous sample is validated.

Reflecting a broadly increasing trend over the study period, Open data were detected in 1,099 articles (43% of evaluated articles). Rates rose from 38% of all articles in 2019 to 50% in 2024 (Figure 1a). Given ODDPub’s known sensitivity of approximately 44 – 50% for open data detection (Deeb et al., 2025), these figures are likely to be conservative underestimates of actual sharing behaviour. The 2024 evaluated rate suggests that true Open data sharing in SBS encompasses the vast majority of articles in recent years, consistent with manually-evaluated data sharing in over 90% of articles sampled from 2023 (Deeb et al., 2025). It is precisely such quantitative findings that shape and motivate the context for this study’s qualitative component.

Open code sharing showed a similarly consistent upward trajectory. ODDPub detected open code in 667 articles (23% of all articles and 26% of evaluated articles), rising from 17% of evaluated articles in 2019 to 36% in 2024 — a doubling over the study period. This increase is consistent with growing journal mandates and community norms around computational reproducibility and aligns with our qualitative findings.

At the author level, detected data sharing frequencies were calculated for the 487 SBS researchers with three or more ODDPub-evaluated articles (Figure 1b). The sharing frequencies were widely spread, with roughly as many authors (49-56, 10-11% of the subset), sharing data in 0%, in 1-20% and in 100% of their evaluated articles. The largest single group of 122 authors, or 25% of the subset, had shared data detected in their publications at a rate ranging from 61–80%, and the median detected data sharing frequency was 75%.

Such high rates reflect a community in which consistent Open data practice is the norm; this assertion is affirmed through selective quotations presented in the qualitative findings. However, a smaller group still rarely shares data. This heterogeneity within a single School points to factors beyond discipline-wide norms — such as sub-field conventions, data type, funding context, or career stage — as drivers of individual variation. This finding is explored further in a working paper (Deeb et al., 2026) and through the qualitative component of this study.

### Qualitative Results

Findings from thirty semi-structured interviews are presented within the three topical areas explored in the interview protocol: *Defining and Operationalising Open Research*, *Influences on Data Sharing Practices*, and *Change in Practice Over Time*. Given the nature of exact transcription, some quotes in this section have been minimally refined so as to present the PIs’ words to be as articulate and as academic as they are. Institute affiliations are listed in Table 1. If an interviewee did not agree to have their comments included, they are not quoted but the contents of that interview still inform the overarching conclusions.

#### Defining and Operationalising Open Research

Principal investigators defined the term ‘research data’ in a range of ways and on multiple scales, acknowledging that it can have a “wider context” (R19) than just their personal or sector’s perception of it. Common elements of their responses included intentionality, stage of development or processing, observation, experimentation, resulting information, documentation, and presentation or publication. Only one respondent referenced Open data, saying “the broadest possible definition of research data would be literally any observation, number, like literally anything that arises. *But* for the purposes of sharing and Open access, I would treat it as kind of the finished product. So, the data that have being generated that will go into a publication,” (R15). This collective definition reveals that openness is broadly not considered a defining attribute of research data amongst the sample of PIs who contributed to this study. Open sharing is a separate concept from research data, for almost all of them.

Across 29 interviews, 17 PIs made connections between code and sharing, openness, or reuse (R1, R2, R3, R4, R6, R8, R10, R11, R12, R13, R15, R16, R20, R21, R26, R29, R30). Though not all of these interviewees necessarily see code as a form of data, they offered concrete examples related to sharing, openness, or reuse like ensuring their code was on GitHub, including it in supplementary materials when publishing, and re-using other people’s code. Even though there is no consensus in SBS that code is a form of data, PIs from all six of SBS’ Institutes connect code as a research output with shared, open or reuse practices. This may, in part, be due to a perceived connection between code and methods. It seemed broadly accepted that the detail of research methods should be shared, hence code should also be shared.

Interviewees regularly made distinctions between their data sharing practices internally within the lab and the university, or for teaching, and their approaches to sharing data externally with a wider public. PIs cited 24 software and repositories as part of their internal data sharing practice, and a further 33 software, platforms and repositories related to their external data sharing practice. For some researchers working with animals, the Granton Museum and the National Museum of Scotland were also named as two places where physical specimens are accessioned, archived and made available. These lists (available in full in the Supplementary Materials 2) indicate that participating PIs and their groups are sharing digital and physical data, as well as code, via at least 59 distinct avenues.

#### Influences on Data Sharing Practices

When weighing their cost-benefit analyses regarding data they do or do not share, PIs spoke much more specifically and for longer about the costs they perceived as compared to few, often vaguely articulated benefits of data sharing they saw. The notion of cost was largely interpreted and analysed in one of two ways: time (R1, R2, R4, R9, R10, R11, R12, R13, R15, R16, R17, R21, R23, R25) and money (R3, R20). Multiple PIs cited both as their predominant considerations for sharing data (R5, R27, R29, R30). Put succinctly by one of the PIs who named both time and money as key considerations was this direct comment: “[G]enerally there’s two costs. There’s the time it takes you to do it, and there’s the financial cost of doing it, right?” (R5). Effectively, two thirds of research participants factor in the time and money it will take when determining what data they will ultimately share.

Time and effort were often paired in respondents’ comments, if not used interchangeably or conflated. Illustrating this, one PI remarked: “The cost to it is time. And at the end of the day, one has to think about whether is it worth the effort, not just for me, but I think for the larger community,” (R4). Other perceived or real considerations when sharing data included potentially jeopardising future research plans (R7, R13, R14, R25, R30), publishing requirements (R19, R28), the study being sufficiently relevant or useful to the field (R6, R9, R11, R17, R18), the intellectually taxing work of verification (R11, R30), and a values-based imperative of openness (R8, R26).

When interviewees did acknowledge the benefits component of the cost-benefit framing of the prompt, commentary was consistently generic and brief. Concretely, PIs made comments like “There’s lots of benefits to sharing it and they are the priority,” (R14) before delving directly into the costs associated. Two PIs (R13, R21) did, however, explicitly articulate perceived benefits of data sharing; these were collaboration and publication.

Among those prompted to reflect on whether any sort of university policy or service, the introduction or application of a particular technology, elements of research culture, or potentially any other factor would change their data sharing cost-benefit analysis, five PIs answered “No.” With regard to university policies or services, responding PIs revealed sensitivity to broader political risk that would impact the university (R29), commented on the lack of perceptible consequences coupled with no tangible incentives like additional storage space (R9), wanted institutional support for a data management unit (R11), and cited the value of the Pure system (R19, R25) in tandem with the university’s existing block grants and read-and-publish agreements (R19).

Standardisation of both process and product surfaced across multiple answers as an influential factor (R13, R23, R27). Issues of insufficient time (R22) and an outsized workload (R10) were described as core components that could drive change in PIs’ data sharing practices. At a foundational level, one PI answered that “a change in the way that publishers, and perhaps funders, view data ownership” and research plans would mitigate the existing reality in which “if you publish, you’ve effectively lost ownership of the data,” (R14). Across Biological Sciences, what “ownership” (and “research effort”) connotes differs wildly from easy-to-repeat lab studies to ecological monitoring, which complicates this stance.

Taken together, these nuanced replies show that there are opportunities for support, including from the University, to reduce the time cost and financial cost of sharing data. The influences on data sharing that most PIs recognise, however, are external to the University.

#### Change in Practice Over Time

Pursuing the notable spike in data sharing as evidenced by Deeb et al. (2025) in their quantitative study, time-bound questions were posed to all interviewees about the extent to which their personal views and practices had changed, pre- to post-pandemic, as well as those of their colleagues. The distribution of PIs’ answers is as follows: 24 PIs did not change their personal views on data sharing during that timeframe; 6 PIs did change their personal views citing personal situations like promotions and getting scooped in that period, and contextual factors like AI advancement as reasons for their shifting views. There is no discernible pattern across field, institute or career stage within the minority group of PIs who did change their views on data sharing practice.

Fifteen PIs self-reported that their personal practices had changed, specifically by becoming increasingly digital (i.e. using Teams, OneDrive, ELNs), being promoted, changing fields, following technological advancements, and following new university regulatory guidelines in accordance with post-Brexit requirements. There is no clear trend across field, institute, or career affiliation within the group of 6 PIs who mentioned (digital) technology when discussing changes in their data sharing practice. Fifteen PIs self-reported that their personal practices had not changed along that timeline due to having changed earlier (vague date ranges mentioned tended to fall between 2010-2017) or already doing *in silico* research.

Five PIs replied that, in their perception, their colleagues’ views on data sharing changed during the time frame; 15 reported that their colleagues’ views did not change. Those who perceived changes commented on a new mindfulness around data sharing pre- and post-pandemic, as well as new thinking around the speed of sharing versus the quality of data shared. Regarding a perceived lack of changing views, multiple PIs echoed the idea that views had shifted earlier and not along a pre- and post-pandemic timeline.

Ten PIs shared that, based on what they have seen, their colleagues’ data sharing practices did change during that time period, sharing examples such as upticks in preprints, increasing adoption of digital tools (i.e. using Teams, OneDrive, ELNs, social media), the prevalence of DMPs, and the complexities of international collaborations as evidence of such shifts. Fourteen PIs, however, said that their colleagues’ data sharing practices did not change over the time frame, explaining rather expectedly that any paradigm shifts had happened years prior or that data sharing is simply a low, unchanging priority for some. Ten PIs responded that they could not answer the questions about their colleagues’ views while 7 interviewees could not comment on their practices, owing to not having seen or talked about any changes to others’ data sharing practices. Within these widely varied responses, no consistent pattern across field, institute, or career stage emerges.

#### Thematic Analysis

Here, findings from the semi-structured interviews are expanded via a thematic analysis comprised of five categories (full codebook in Supplemental File 3, see also Data Availability). Each category is named and defined as follows: *Personal Values* relates to interview content pertaining to one’s personal priorities, expectations, responsibilities, and individual conduct within a research context; *Social Dynamics* relates to interview content pertaining to the intrapersonal and relational elements of research; *Research Practice* relates to interview content pertaining to practical actions, behaviours, practices, and factors in conducting research; *The Temporal* relates to interview content pertaining to time as a finite resource, timing, and change over time; and *Research Infrastructure* relates to interview content pertaining to structural parameters that shape research practice and agendas inside and outside the university. Table 2 enumerates the references to each sub-category.

**Table 2.** Thematic coding results. The number of references to each Category or Sub-category in the thematic analysis of exact interview transcripts is listed (References), along with the number of Interviews in which each was coded (Interviews). Sub-category references do not sum to Category references due to multiple coding.

|  |  | **Refer-ences** | **Inter-views** |  | **Refer-ences** | **Inter-views** |
| **Category** | **Personal Values** | 206 | 30 | **Social Dynamics** | 283 | 30 |
|---|---|---|---|---|---|---|
| Sub-categories | Fun | 16 | 9 | Collaboration | 90 | 25 |
|  | Morals | 130 | 27 | Competition | 78 | 22 |
|  | Research Integrity | 103 | 26 | Concern + Vulnerability | 41 | 21 |
|  | Trust | 26 | 14 | Norms + Etiquette | 73 | 25 |
|  |  |  |  | Science Communication | 37 | 18 |
|  |  |  |  | Self-Deprecation | 7 | 6 |
|  |  | **Refer-ences** | **Inter-views** |  | **Refer-ences** | **Inter-views** |
| **Category** | **Research Practice** | 369 | 30 | **The Temporal** | 220 | 30 |
| Sub-categories | Environmental Sustainability | 5 | 4 | Futures Orientations | 41 | 23 |
|  | International Elements | 23 | 13 | Generational Considerations | 42 | 19 |
|  | Making Research Visible | 205 | 29 | Technological Developments | 57 | 23 |
|  | Risk | 36 | 20 | Time as a Commodity | 110 | 29 |
|  | Standardisation | 89 | 25 |  |  |  |
|  | Training | 53 | 17 |  |  |  |
|  |  | **Refer-ences** | **Inter-views** |  |  |  |
| **Category** | **Research Infrastructure** | 241 | 30 |  |  |  |
| Sub-categories | Export Control | 9 | 5 |  |  |  |
|  | Funder Requirements | 40 | 20 |  |  |  |
|  | Institutional Critiques | 56 | 22 |  |  |  |
|  | Institutional Support | 72 | 25 |  |  |  |
|  | Journal Requirements | 85 | 27 |  |  |  |

#### Personal Values

Pertaining to one’s personal priorities, expectations, responsibilities, and individual conduct within a research context, the construct of *Personal Values* is defined through accountability, fun, morals, research integrity, transparency, and trust. Among these sub-categories, *Morals* is referenced most frequently with 130 direct references across 27 interviews. Research participants spoke to issues of moral imperative when it comes to data sharing, the feel-good nature of altruism and generosity, and the value judgments they placed on openness. Queried terms (and related stems) include: ‘value,’ ‘ethic,’ ‘moral,’ ‘good,’ ‘for good,’ ‘open,’ ‘openness,’ ‘generosity,’ and ‘altruism;’ close transcript review also yielded additional references.

#### Representative of the *Morals* construct, one PI shared in a composite quote

“I always had the view that people are entitled to keep their data until they publish it…[M]aybe without anybody ever saying this explicitly, I just had my impression that’s kind of some almost kind of like moral code of how you do science that I’d internalised somewhere that data that underlies something that you’ve put out into the world should be accessible such that it could be subject to query and investigation,” (R7).

The prevalence of *Morals* surfacing in this data is reflective of the epistemic virtue raised by Attenborough (2021), and ties to the “intimate forms of relationality and trust” that Leonelli (2023, p.43) establishes as essential to the “quest for *judicious connections* among researchers” in Open science. One relevant caution is then to not categorically assign ‘Open’ with ‘good,’ ‘moral,’ or ‘right,’ such that practices other than Openness become ‘bad’ or ‘wrong’ by implication, but rather to navigate data sharing rationales and power dynamics critically in a way that accounts for context as is referenced by the dictum ‘as Open as possible, as closed as necessary,’ or as advocated by the CARE Principles (Global Indigenous Data Alliance, 2019).

#### Social Dynamics

Relating to the intrapersonal and relational elements of research, the construct of *Social Dynamics* is comprised of sub-categories including collaboration, competition, concern and vulnerability, norms and etiquette, science communication, and self-deprecation. The sub-category *Collaboration* is referenced the most frequently with 90 direct mentions across 25 interviews. PI’s described their cooperative work within the School, highlighted their generative partnerships outside the University, and referenced the delicate nature of working with others when it comes to issues of readiness, logistics, and planning future research. Queried terms (and related stems) include: ‘collaborate,’ ‘together,’ ‘share,’ ‘work,’ ‘co-,’ ‘with,’ ‘partner,’ and ‘cooperate;’ again, full transcript review yielded additional references.

#### Speaking to the frequently juxtaposed relationship between collaboration and competition, one PI remarked

“There is a very interesting tension between the two, because even in [a] competitive field, probably the best way to compete is to collaborate. So, I don’t think anyone does science completely in isolation from others anymore, so I don’t think that really is a realistic kind of notion. I think there is competition, but people also collaborate and part of the reason for collaborating is to get on in competition…It’s fun to collaborate…You often can do something that either one of you couldn’t do in isolation,” (R17).

Entangled in this commentary on collaboration are strands of career advancement, dependency on funding and also one another, and how timing can play a role in being a collaborative researcher. It follows then that *Competition* was a close second in prevalence for this category being referenced 78 times across 22 interviews. What the emphasis on *Collaboration* arguably indicates is that despite a very real awareness of the competitive nature of scientific research, a strategic way to perform broadly held moral convictions about openness is through targeted collaboration.

#### Research Practice

Concerning practical actions, behaviours, practices, and factors in conducting research, the construct of *Research Practice* entails environmental sustainability, international engagement, risk, standardisation, training, and visibilising research. Within this broader category, the sub-category *Making Research Visible* was most prevalent with 205 references across 29 interviews. PIs’ efforts to publicise their research externally are at the core of this sub-category; it is distinct from *Science Communication* in that the focus is on depositing data and publishing rather than, for example, socialising one’s early research before publication at a conference. Interviewees’ comments reflect the committed and consistent efforts they make to ensure their data and findings are available via legitimate avenues and spotlight the multitude of requirements necessary to meet in order to publish. Queried terms (and related stems) include: ‘deposit,’ ‘upload,’ repository,’ ‘put,’ ‘publication,’ ‘publish,’ ‘negative data,’ ‘available,’ and ‘embargo;’ further transcript review also resulted in additional references.

Also central to this strand of analysis is the role and perception of bioRxiv, a pre-print server dedicated to Biology research. The term was mentioned 65 distinct times across 10 interviews. While participating PIs broadly spoke to their belief in the importance of bioRxiv and the paradigm shift toward openness it ushered in, there are those that remain keenly aware of the exposure registering pre-printed data can result in. One PI highlighted this somewhat recent scooping experience in a composite quote from one section of the interview:

“I have been stung by bioRxiv, I would say…But that was definitely a case of me, of us sharing data and it causing a problem for both for me and for the people that were working on this in terms of the novelty…It made me have a recourse thinking about how these things, how to share data, how to sharing these observations.” (R28).

Reflections such as this encapsulate the competing priorities shaping research practice. Though there is no confusion around the speaker’s moral clarity, collaboration, in this case, belied embedded power dynamics and practicing openness, in this instance, did not result in categorically positive or beneficial outcomes for all involved. As such, it is an effective illustration of the many factors that are at play when it comes to a PI’s decision of how, when, and under what circumstances they will make their research visible.

### The Temporal

Pertaining to elements of time, *The Temporal* construct consists of sub-categories including time as a commodity, generational considerations, futures orientations, and technological developments. The most referenced sub-category is *Time as a Commodity* and was mentioned 108 times in 28 distinct interviews. This commoditisation of time spanned the notional to the material, with PI’s speaking broadly about scarcity and effort, and more specifically about money, contract hours, staffing needs, consequences of spending time (or not), and prioritisation amidst realistic limitations. Queried terms (and related stems) include: ‘time,’ ‘money,’ ‘contract,’ ‘hour,’ ‘day,’ ‘week,’ ‘embargo,’ ‘staff,’ ‘spend,’ and ‘average;’ contextualised review of the transcripts also generated references.

As shown earlier, two thirds of research participants factored in time and money required when determining what data to share. Beyond that specific interview question, PIs’ commentary indicates an equivalence made between time and money via commoditisation. Straight and to the point, one interviewee said plainly: “Time is money, and also money is money,” (R30). It follows, then, that PIs are carefully and thoughtfully questioning if it is “worth investing the time” to make a “data set or a strain or technology or process…publicly accessible,” (R27).

Worth mentioning briefly is that no participating PIs spoke about deleting data or files in the context of their own research, even despite the real or perceived high costs of storage. As the converse of deletion, the act of archiving data was also referenced, though clear understanding of DataVault’s availability, purpose, and distinguishing features was not consistently on display. DataVault is a long-term data archiving service offered by UoE and ostensibly a key element of researchers’ data management plans across the university.

Distinguishing this category is its orthogonal nature as *The Temporal* extends to and through sub-categories in other categories such as *Making Research Visible*, *Standardisation*, and *Research Integrity*. That time is conceptualised, felt, and spoken about as a constrained resource in the context of data sharing points to the participating researchers’ daily challenges around prioritisation, overload, and (in)efficiencies. Though the present is certainly dynamic for these PIs, their thoughtfulness to look forward and orient themselves in the future while also remaining capable of looking back and accounting for generational considerations of their early-career lab members underscores the idea that time is both a continuum and a commodity.

### Research Infrastructure

Related to structural parameters that shape research practice and agendas inside and outside the university, the construct of *Research Infrastructure* is defined through institutional support, institutional critiques, funder requirements, journal requirements, and export control and regulation. Within this category, the most referenced sub-category is *Journal Requirements*, registering 85 times across 27 interviews. Interviewees commented on the authoritative position journals occupy and the extent to which it drives their practice; they also spoke frequently to elements of research culture, like the paradigm shift towards pre-prints, evolving policies on ethics approvals, or peer review practices, as they pertained to journal requirements for publication. In some interviews, the topics of publishing raw and negative data were broached, though no consistent approach was shared amongst the PIs that surfaced it, likely due to their differing sides of the field. Queried terms (and related stems) include: ‘journal,’ ‘article,’ ‘publication,’ ‘article,’ ‘publish,’ requirement,’ and ‘policy;’ other related comments in context yielded additional references.

Speaking to a fundamental idea that totally comprehensive sharing data is not entirely aligned with meeting journal requirements, one PI shared that “…there’s a balancing act of trying to get everything out there, but also trying to tell a most concise story that’s going to be well received by the reviewers and the journal,” (R22). Practically speaking, another interviewee said “…more and more scientific bodies are requesting [data sharing]. So, this could either mean that journals are much more likely to say you need to archive your data before it connects it for publication,” (R12). Remarks like these reflect a keen awareness on the part of PIs that the publishing system and infrastructures they are operating in are far from ideal. Indeed, one PI characterised it as “quite broken,” adding that “it started out broken and it’s only got worse,” (R25).

Following from these *bona fide* realities and well-considered critiques then are difficult-to-answer, if not explicitly uncomfortable, questions about Open Science and Open Research for metascientists, university leadership, funders, big publishing – and Biology researchers themselves. Who benefits, when, and to what extent? What are the unintended consequences of data sharing policies vis-a-vis publication requirements? Who or what is guiding those in charge of managing these research systems? Whose responsibility is it to change the system? Is it worth risking change to end up with something potentially worse? How would one even begin to evaluate that? Questions like these offer a relevant pathway through which to enter the *Discussion* in the next section.

## 5. Discussion

Empirical findings from this study show that, although only one research participant out of 30 noted openness as a defining attribute of research data, Biological Sciences PIs are indeed sharing and visibilising their data in scores of distinct ways. They frequently cited openness or sharing as a defining attribute of research code, in contrast to data. Their views towards and practices around data sharing are contingent on context and circumstances. The effort of Open data sharing in time and cost was prominent in their responses and this seems aligned to the cognitive distinction that we highlight above: openness is not a defining attribute of research data, so the effort of sharing is seen as additional to the generation of research data, not a part of it. The quantitative findings presented here show that the detected rate of data sharing was already high in 2019 , suggesting that views towards and practices around making data open had changed before this interval. This claim is buttressed by the PIs’ self-reported change in the qualitative findings that the paradigm shift in their data sharing practice had occurred closer to 2015, though recall of exact timing was admittedly fuzzy and related to when bioRxiv launched.

Due precisely to the contextualised nature of the PIs’ data sharing practices (i.e. real or perceived time constraints, variable requirements from funders and journals), a range should be anticipated when it comes to data accessibility and reusability. As such, we submit that ODDPub results are useful for quantitatively establishing a lower bound in the frequency of data sharing. No such tool currently detects all Open data in articles (Jacobs et al., 2026). Extrapolating from various measures of ODDPub’s sensitivity suggests that the 50% of detected Open data in SBS articles from 2024 corresponds to a true frequency of Open data sharing in the majority, two-thirds or more, of SBS research articles. It is also important to reiterate that the sample corpus used in Deeb et al. (2025) did not include any publications from the Institute for Evolution and Ecology. However, findings from the quantitative data presented above includes all articles from that institute and nine of its PIs are represented in the qualitative results. As such, our comprehensive results here are more broadly representative than the earlier study.

Any comprehensive analysis must also include an examination of what was “missing” or didn’t surface meaningfully. The quantitative study was limited to data shared in journal articles, and 13% of those could not be analysed. Regarding the qualitative interview data, two caveats apply to the discussion of university policy, academic societies, and commercialisation. One is an acknowledgement that the interview protocol was not designed to elicit specific answers about those three things directly; as such, that they would be “missing” topics is then not entirely unforeseen. The second caveat is that a follow-up question to many of the PIs’ cost-benefit analyses did suggest university policy as a potential lever for change, therefore increasing chances of it coming up in their replies.

### Institutional policies

Chief among the notably absent topics was university policy, at any level. NVivo queries indicate that the term “policy” registered 11 times in 8 interviews when pertaining to the university. In only 7 cases across 5 interviews, however, did the comment or question relate to data sharing (R1, R4, R8, R9, R10, R13, R18, R23 with R24). This low incidence rate is arguably indicative of a knowledge gap. Underscoring this point, one PI shared this frank comment: “If the university is going to instill a policy, it doesn’t change anything at the end of the day,” (R4). As for the potential unintended consequences of university data sharing policies, the same PI made this composite comment: “Implementing it as a policy, that would make forcing people to do something. And that would create resentment…Any kind of policy where it becomes a policy, then it loses its meaning at some point,” (R4). Amongst those PIs aware of existing university or school data sharing policy, there is clearly a credibility issue as evidenced through this critique: “I think with the universities, they don’t have a clear kind of data policy. They have repositories, but you have to pay. So that comes off my grant or whatever, but it’s just not clear what they can offer,” (R13). As for pertinence to students, another interviewee remarked: “The university policy [says] PhD students have to have a data management plan. But that’s not enforced, and it’s not checked, and it’s not accounted for,” (R8).

Taken together, these basic statistics and relevant quotes signal a need for building awareness and legitimacy alike. Telling people *what* to do is frequently more effectively when also offering avenues for *how* it can be done. Translating that principle here, the PIs are saying clearly that they are not necessarily aware of highly relevant institutional policies, and therefore subsequently and broadly not engaged in operationalising them. Regarding R13’s point on cost, the University’s public dissemination repository DataShare is in fact free for all staff, though its DataStore storage for private, ongoing research is costed above a basic allocation. Furthermore, the policies that do exist are not seen to “have teeth.” The University has not enforced its research data policies (originally from 2011, updated 2021). The School adopted its first research data policy within our research interval, including the technical capability for monitoring but also without enforcement. Our interviewees as a group are already converted to the notion of data sharing (appropriate to their context) as evidenced by the high prevalence of references in the *Morals* sub-category. This underscores the opportunity for the School or University to normalise the policy expectations by making it abundantly clear how existing policy reads and why, and what resources are available to actualise the policy. The institution can also commit to legitimising policy requirements for faculty and students by going beyond communicating the policy to monitoring, evaluation and learning.

Data sharing is under way, that is irrefutable; the question now is how to support its momentum strategically. Also analysed at the level of the university – though not exactly missing – are the contrasting sub-categories of *Institutional Support* (referenced in 25 interviews 72 distinct times) and *Institutional Critique* (referenced in 22 interviews 56 distinct times). Neither of these sub-categories surfaced as most prevalent in their shared category of *Research Infrastructure,* where *Journal Requirements* were referenced 85 times. That ‘*Support*’ registered at a similar frequency to ‘*Critique*’ is indicative of a research environment and culture at UoE that is meeting a range of data management needs for participating SBS PIs, including providing robust IT infrastructure, while still having areas in which to improve, such as the reducing the cost of data storage.

### Learned societies and commercialisation

Academic or Learned Societies are another ostensible force for change given their commitment to scholarship and advancing their particular area of the field. NVivo queries show that the topic of societies was present 4 times across 4 interviews (R10, R17, R18, R29). PIs speaking to this topic commented on a wide range of engagements with societies. One interviewee appreciated “[t]hat there’s some guides from the British Ecological Society about reproducible code or data management,” (R10) while another shared that “most of the journals that [they] publish in will be society journals, and they will have a requirement that data has to be uploaded, normally on Dryad,” (R17). A different PI with a leadership role in this emerging field commented on a society’s role when standardising shared protocols saying that the International Society for Extracellular Vesicles will “survey the whole community” to ultimately generate “this nice set of guidelines that come[s] out every three to four years,” (R18). Academic societies’ distinctive perch spanning publishing to public engagement make them prime actors in the movement to support and facilitate appropriate data sharing specifically due to their reach and links to the academy. As compared to top-down institutional policies, Open advocates could capitalise on this comparatively more grounded and organic avenue to build momentum in the movement.

It was referenced earlier that the School of Biological Sciences does not have the largest commercial engagement in its College; as such, that the topic of commercialisation would not then appear frequently is to be expected. Commercialisation and its links to data sharing practice did, however, surface in 6 interviews (R1, R13, R22, R23 with R24, R25, R30) per NVivo queries of related terms. In cases where PIs (and their students) had industrial partners, commercialisation was discussed through brief anecdotes about publishing embargoes and “thinking twice about sharing [data] in conversation,” (R23). Tensions around ensuring students’ future jobs, publishing affordably, publishing meaningfully within the constraints of working with proprietary data (i.e. large pedigrees), and navigating the relationship between the UoE’s Research Office and commercial entities providing services such as reagent distribution were also spoken to. While one interviewee (R24) was emphatic at the time that industrial partner policy had not “influenced the way [they]’ve conducted [their] research,” that research process is ultimately a very different thing than the findings, data, and outputs it generates, thus underscoring a related point made by a PI understanding those in “an extremely competitive field” or doing “work which might one day be commercialised” that being “more closed” could be a logical outcome (R30). Across even just these select interviews, commercial elements prove to be an influential component for some when determining what data can be shared, when and where, and with whom.

As a final brief point, future research into SBS’ data sharing practices will necessarily need to find ways of identifying, understanding, and contending with the domino-effect implications of AI. Whether it be the production of AI “slop,” hallucinated sources and data sets, or simply a lack of clarity around the publishing author’s use of AI in their own process, working with and relying on Openly shared data is an increasingly fraught endeavour (Keller and Tarkowski, 2021). That our current datasets include or reference publications from 2023 means that AI is part of the context for our project.

## 6. Conclusion

This mixed-methods study has presented insights on data sharing practice within an institutional context, framed by a quantitative ODDPub analysis and elaborated via a thematic analysis of semi-structured interviews. At the University of Edinburgh’s School of Biological Sciences, a striking internal contrast emerges: While Openness is widely not articulated as a defining attribute of research data, PIs are evidently sharing data in scores of places in ways that are increasingly complete and consistent. Future metascience must now examine how researchers’ thinking, saying, and doing are aligned – or are decoupled – in order to parse and further understand the tensions, opportunities, and the implications of Openness in the Biological Sciences.

## Acknowledgements

We are very grateful to Rogan Dixon for providing the publication dataset, to Daniel Thédié for automating the quantitative analysis, and for extensive and insightful discussion: Louise Bezuidenhout and Thed van Leeuwen (CWTS, Leiden), Niki Vermeulen and Alex Peden (UoE CoARA project 2025) and the BioRDM team.

## Data Availability Statement

The corpus of SBS articles analysed by ODDPub, along with the article-level ODDPub results, are included in Open data on the University of Edinburgh DataShare repository, doi:10.7488/DS/8181. Summary statistics are shared in Supplementary Data File 1. Due to the risk of participant re–identification within a single department, we do not share full interview transcripts. The interview protocol, list of mentioned repositories and the codebook developed for the report’s thematic analysis are shared in Supplementary Files 1-3. A larger set of longer, anonymised illustrative quotations and discussion are shared in a working paper (Spring and Millar, 2026). Supplementary Files will be shared in an appropriate repository upon journal submission.

## Author Contributions

Per CRediT roles, authors are responsible for the following in alphabetical order:

- Alli Spring (qualitative component) – Conceptualisation, Data curation, Formal analysis, Investigation, Methodology, Project administration, Validation, Visualisation, Writing (original draft, review and editing)
- Haya Deeb (quantitative component) – Formal analysis, Investigation, Methodology, Writing (review and editing)
- Andrew Millar – Conceptualisation, Formal analysis, Funding acquisition, Methodology, Project administration, Supervision, Writing (review and editing)

## Use of Generative AI

No authors used generative AI in writing this article. The brief utility code to link ODDPub results files to article metadata was written in Microsoft Visual Studio including a Claude Codex plugin, with any contributions reviewed by the author (HD). Per the University of Edinburgh’s approved practices, Microsoft Office 365’s speech-to-text AI was used in the interview transcription process. All transcriptions were also reviewed manually by the author(s) and made available for review by interviewees.

## Supplementary Materials (1-3 included below for preprint)

Supplemental File 1. Interview protocol.

Supplemental File 2. Repositories, facilities and software used for data sharing.

Supplemental File 3. Qualitative Inductive Codebook.

Supplemental Data File 1. ODDPub evaluation of articles from SBS 2019-2024, summary results for Open Data (plotted in Figure 1a) and Open Code as an Excel spreadsheet in .XLSX format.

### Supplemental File 1: Interview protocol

Interviews followed a generalised, three-part protocol pertaining to the PI’s understanding of and approach to doing Open research, the factors that influence their thinking and practice around data sharing, and changes they may have perceived about data sharing over time. Interviews were designed to yield an overview of practice and motivations, as well as to spotlight the ways in which participants considered any intersections between their work and the wider Open Science movement. Selected quotations (as permitted by participants) are included in the study’s thematic analysis.

The average interview lasted approximately forty-five minutes, though in the case of PIs with limited time, abbreviated interviews were conducted and lasted less than 30 minutes. Participants had the option to pass on any question that they did not want to speak to without an explanation. All interviews occurred at the participant’s preferred time and location (including on Teams in select instances). All participants agreed to audio recording their interviews; recordings were held only temporarily on a secure server to support transcription efforts.

Though not every question was asked to every interviewee (dependent on variables like interview duration), a typical interview protocol followed this three-part approach. **Questions that were asked of every research participant are in bold**; they are the basis for the interview inventory analysed in the report. Contemporaneous follow-up questions were completely customised and highly dependent on what the research participant had shared prior and the PI’s areas of expertise or engagement. As a point of order, no interviewee was asked any question pertaining to protected characteristics (i.e. gender) and all findings in the report are anonymised.

### Semi-Structured Interview Protocol

#### Defining and Doing Open Research

- Defining data

- ***How would you define ’research data’ and what experiences inform your definition?***
- ***What are the main types of data you produce? Would you also produce code?***
- ***Talk to me about how, where, and with whom your group shares data.***
- Familiarity and alignment with FAIR Principles

- *To what extent are you aware of the FAIR Principles?*
- *To what extent do you practice the FAIR Principles?*
- *Acknowledging their prominence, how closely do your personal research principles align with FAIR?*
- *Is any part of it particularly spot-on or problematic to you?*

#### Influential Factors

- Multiple facets of data sharing

- *In the field of STS, five facets of data sharing surface regularly: the social, the political, the technical, the contextual, and the economic. Which one (or two) of these areas impacts your data sharing practices most substantially and how?*
- *Are there other impacts on data sharing that we should be thinking about? If so, would you elaborate?*
- Cost-benefit logics applied to data sharing

- ***Data sharing comes with a cost. Talk me through how you think about the cost-benefit analysis of what data you share and what you do not.***
- ***What by way of university policy or services, technology, research culture, or some other factor would change that equation for you?***
- Social-Emotional barriers to data sharing

- *In your work, what concerns beyond the technical and the practical do you have about sharing your data?*
- *Are such concerns discussed amongst your colleagues? If so, are there any commonalities or a consensus around the topic?*

#### Perception and Change

- Expectations
  - *When it comes to data sharing, what expectations do you have of others in your field?*
  - *Do the expectations you have of yourself and your research group differ at all from that standard?*
  - *If expectations are low: What changes, major or incremental, could increase your expectations (of others or self)?*
- Evolving perceptions of data sharing
  - ***To what extent have your views on data sharing changed since pre-pandemic times?***
  - ***To what extent have your practices regarding data sharing changed since pre-pandemic times?***
  - ***To what extent do you see colleagues’ views on data sharing as having changed since pre-pandemic times? What makes you say that?***
  - ***To what extent do you see colleagues’ practices regarding data sharing as having changed since pre-pandemic times? What makes you say that?***
  - University framing and practice
    - *To what extent have university services or particular offices enabled your data sharing practice? Which ones and in what ways?*
    - *To what extent has BioRDM been a source of support or shaped the way you do Open and FAIR research in your group?*

#### To Close

- *Why did you agree to be interviewed?*
- *Is there anything else you anticipated me asking about or think I should have asked about that I didn’t? If so, would you elaborate?*
- *Is there anyone else you think we should speak with?*

#### Supplemental File 2: Repositories, facilities and software used for data sharing

PIs cited the following **24 facilities and repositories** (in alphabetical order) as part of their **internal data sharing practice**: Ashworth Compute Cluster, Benchling, Centre for Optical Instrumentation Laboratory (COIL), DataShare, DataStore, DataSync, DataVault, Discovery Research Platform for Hidden Cell Biology, EDI Cluster, Git, GitLab, Google [Drive], Group webpage, Hard drives, Jupyter, Lab notebook (physical), Local server, Markdown, Microsoft applications (ex. Excel; PowerPoint; Word), OMERO, OneDrive, RSpace, St. Kilda Soay Sheep Project Database, and Teams.

Note that some of these resources such as the Benchling electronic lab notebook or Google Drive are hosted external to the University of Edinburgh but were mentioned in the context of internal data sharing within the University. The facilities starting with Data… are centrally hosted by the University’s Information Services.

PIs named the following **33 software, platforms and repositories** (in alphabetical order) related to their **external data sharing practice**: Addgene, Biological Magnetic Resonance Bank, bioRxiv, C. elegans Genome Center, Docker Hub, Dryad, Electron Microscopy Data Bank (EMDB), European Nucleotide Archive (ENA), Electron Microscopy Public Image Archive (EMPIAR), Europe PMC, Figshare, GenBank, Geneious, Genome Browser, Gene Expression Atlas, Gene Expression Omnibus (GEO), GitHub, Image Data Resource (IDR), iRecord, Meiotic Divisions Proteomics, National Center for Biotechnology Information (NCBI), OpenNGS, Phenoweb, PomBase, Preventing Plastic Pollution with Engineering Biology (P3EB) Mission Hub, PRoteomics IDEntifications Database (PRIDE), Protein Data Bank (PDB), Protein Design Archive, ProteomeXchange, protocols.io, Proton Drive, PyPI, Sequence Read Archive (SRA at NCBI), and Zenodo.

Sharing physical specimens was not the focus of our study but additionally, for some researchers working with animal specimens and palaeontology, the Granton Museum Collection Centre and the National Museum of Scotland were named as two places where physical specimens are accessioned, archived and made available.

These composite lists indicate that participating PIs and their groups are sharing digital and physical data, as well as code, via at least 59 distinct avenues.

#### Supplemental File 3: Qualitative Inductive Codebook

As laid out below,

our thematic analysis recognised **<u>Five Categories</u>** (bold headings) and

- 4-6 sub-categories in each (bullet points) = *topics coded to this sub-category (in italics)*.

##### Personal Values

*Related to interview content pertaining to one’s personal priorities, expectations, responsibilities, and individual conduct within a research context*.

- Fun = joy of sharing, reason for interviewing
- Morals = altruism, openness, “for good,” value judgments, generosity
- Research Integrity = transparency (within lab, beyond lab, ELNs, showing your work), accountability (personal, within the lab, to the field, to the funder), honesty, respect, responsibility
- Trust = trustworthiness, being trustworthy, suspicion, consequences, confidence

##### Social Dynamics

*Related to interview content pertaining to the intrapersonal and relational elements of research*.

- Collaboration = working together, readiness, co-writing, cross-institutional, collegiality
- Competition = competitive fields, being first, protectionism, avoiding overlap/ redundancy, novelty
- Fear + Vulnerability = getting scooped, making errors publicly, (in)accuracy
- Norms + Etiquette = reaching consensus, making requests, granting requests
- Science Communication = conference attendance, engagement in schools, public engagement, social media

• Self-deprecation = *downplaying expertise, assuming others are doing more, assuming others are doing better*

##### Research Practice

*Related to interview content pertaining to practical actions, behaviours, practices, and factors in conducting research*.

- Environmental sustainability = data storage, shipping, plastic use
- International engagement = cooperation with universities abroad, government consultations
- Risk = sharing data too early, misuse, misappropriation of time
- Standardisation = processes of data documentation, presentation, storage
- Training = intra-lab, PhD students, postdoctoral researchers, pedagogy, systematic approach
- Making research visible = deposits in repositories, publications, sharing negative data (*not Science Communication)

##### The Temporal

*Related to interview content pertaining to time as a finite resource, timing, and change over time*.

- Futures orientations = future-proofing, job prospects, timing
- Generational considerations = management, career phase, job permanence, age
- Technological developments = launch of PLOS, launch of bioRxiv, ELNs, hybrid working, AI advancement, remote (data) access
- Time as a commodity = time is money, limited contract hours, temporal dimension of ‘cost,’ quantity/ duration/ amount, ‘worth it?’

##### Research Infrastructure

*Related to interview content pertaining to structural parameters that shape research practice and agendas inside and outside the university*.

- Export control + Regulation = Brexit, national security, government policy, university policy
- Funder requirements = DMPs, pre-award stipulations, post-award stipulations
- Institutional critiques = price of Data Store, confusion on storage options, disproportionate data storage costs for “young labs,” communication channels
- Institutional support = digital infrastructures, Digital Research Services, IT department, BioRDM, Cryo-EM facility, Library, core managers
- Journal requirements = submission guidelines, adhering to review process edits, publication stipulations, repository deposits

